# ProSift: Ultrafast sequence-based contrastive learning for billion-scale virtual screening

**DOI:** 10.64898/2026.12.29.777233

**Authors:** Zhenqiang Zhang, Zhihao Wang, Yang Liu, Yuanyuan Qu, Weifeng Li

## Abstract

Efficiently enriching active ligands across chemical spaces of tens of millions of compounds and beyond is a central challenge in virtual screening. Conventional structure-based approaches are constrained by the computational cost and cascading errors of three-dimensional (3D) receptor structures, binding-pocket localization, and pairwise conformer sampling; although existing sequence-based interaction models remove structural prerequisites, they still require pairwise joint computation and cannot reuse ligand representations across targets. Here, we present ProSift (Protein-sequence-guided ligand Sifting), a sequence-guided dual-encoder virtual screening framework trained via target-anchored contrastive learning. ProSift pairs a frozen ESM-2 protein tower with a ligand tower that fuses ChemBERTa representations and Morgan fingerprints through a gating mechanism, independently mapping protein sequences and small molecules into a shared space (2.64 M trainable parameters) to enable cross-target reuse of ligand embeddings. By forcing each known active ligand to compete under the same protein query against chemically similar neighbors, cross-target active molecules, and random background compounds, ProSift effectively mitigates ligand bias. Across DUD-E, DUD-AD, DEKOIS 2.0, and LIT-PCBA, ProSift achieves EF1% values of 52.81, 19.02, 24.03, and 9.06, ranking first among compared methods on the first three benchmarks and retaining robust enrichment after stringent similarity-filtered retraining. On a single NVIDIA A100 GPU, scoring 99.5 billion protein–ligand pairs across 10,000 human proteins and nearly 10 million ligands takes 18.99 min from a cold start and only 2.39 min from a warm start reusing precomputed ligand vectors (693.7 million pairs/s, 7.9× speedup). ProSift provides a fast, scalable first-stage retrieval pathway for structure-free targets and proteome-scale virtual screening.

## Introduction

Discovering small-molecule ligands that modulate the function of a target protein is the starting point of target-directed drug discovery. As synthetically accessible chemical libraries have expanded to tens of millions and even billions of compounds, ^1–3^ efficiently compressing chemical space and reliably enriching active molecules at the top of ranked lists has become a core challenge in lead discovery. Conventional molecular docking is simultaneously constrained by two bottlenecks—structural prerequisites and computational overhead (Fig. 1 a): ^4,5^ on the one hand, even when structure prediction models such as AlphaFold compensate for missing experimental structures, ^6,7^ the coexistence of multiple candidate pockets and receptor conformational flexibility still introduce substantial uncertainty,^8,9^ allowing upstream structural and pocket errors to propagate sequentially into final rankings; on the other hand, across multiple targets and ultra-large libraries, pairwise conformational sampling and pose scoring incur prohibitive computational costs, severely limiting screening breadth and efficiency.

**Figure 1:**
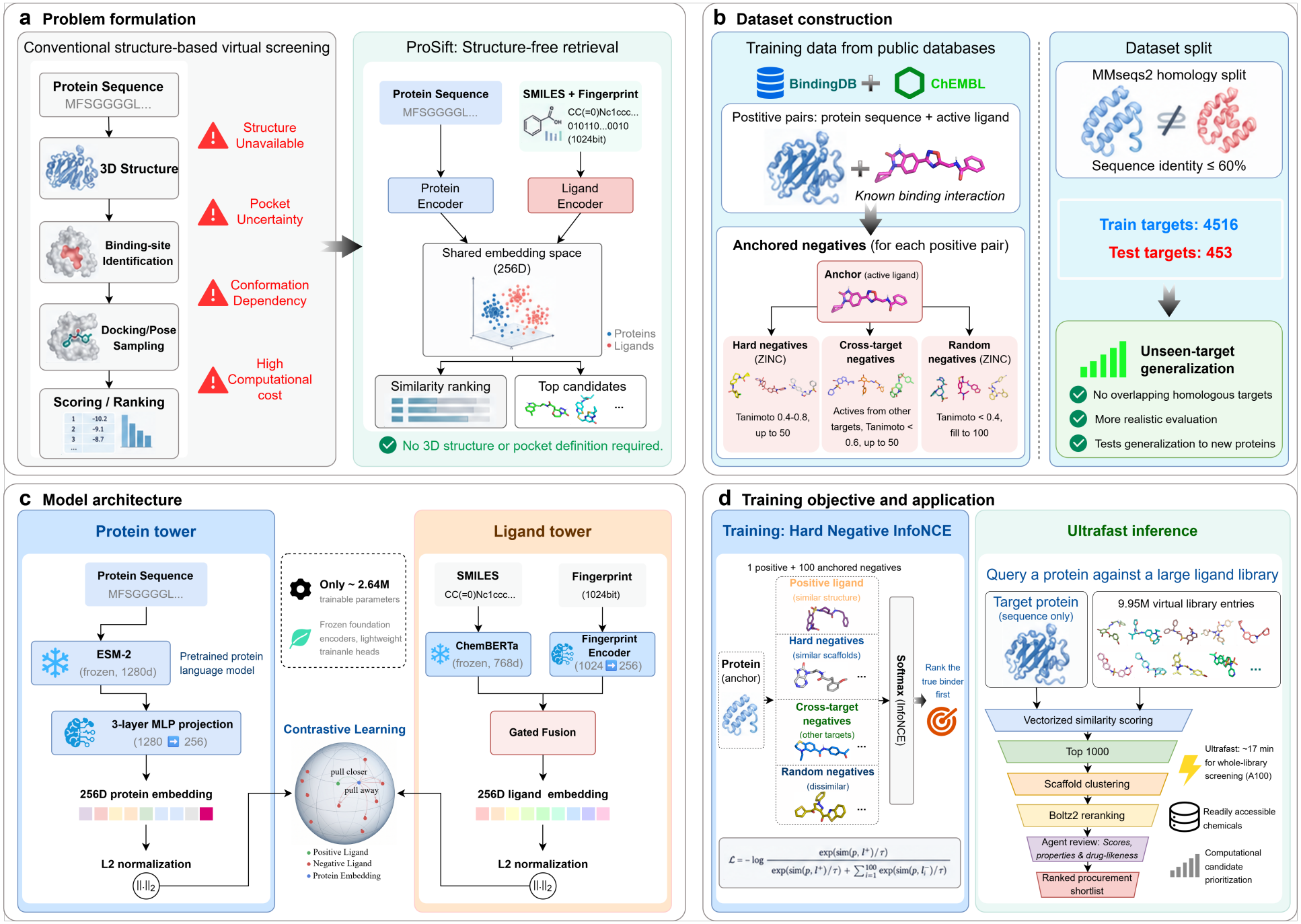
Overview of ProSift framework, dataset construction, and contrastive training. **a**, Comparison between conventional structure-based virtual screening bottlenecks and the sequence-guided retrieval paradigm of ProSift. **b**, Dataset splitting from BindingDB and ChEMBL and three-stage target-anchored competing candidate construction. **c**, Dual-encoder architecture with frozen backbones, lightweight projections, and gated multimodal fusion. **d**, Target-anchored InfoNCE training and high-throughput screening workflow for large compound libraries (zero-precomputation streaming screening of the 9.95M-ligand library takes ≈17 min on a single A100 GPU; see Section 3.3 and Fig. 4b).

Recent studies have pursued two distinct directions—computational acceleration and removal of structural dependence—yet have struggled to combine both in ultra-large first-stage screening. Along the structure-based route, GPU-accelerated docking tools (such as Uni-Dock) ^10^ and deep learning scoring functions (such as RTMScore) ^11^ improve search speed and pose evaluation accuracy, respectively, but still require generating or evaluating 3D poses for each protein–ligand pair. Contrastive retrieval methods such as DrugCLIP independently encode binding pockets and ligands, bypassing pairwise conformational search via vector similarity, ^9,12^ yet still depend on 3D structures and pocket detection on the query side. Along the sequence-based route, BIND demonstrates that protein sequences and 2D molecular structures alone suffice for competitive candidate ranking, ^13^ but its cross-modal cross-attention still requires joint computation for every protein–ligand pair, preventing reuse of ligand representations. Consequently, first-stage screening of multimillion-compound libraries across many targets still requires a new paradigm in which queries can be initiated directly from amino acid sequences on the target side while independent ligand representations can be reused across targets.

To meet these requirements, we propose ProSift (Protein-sequence-guided ligand Sifting), a protein sequence–guided virtual screening framework built on target-anchored contrastive learning. Architecturally, ProSift adopts a decoupled dual-encoder design: ^14,15^ the protein tower extracts sequence contextual representations using a pretrained language model, ^16^ while the ligand tower fuses SMILES semantic features with Morgan topological fingerprints via a gating mechanism, ^17,18^ projecting both into a shared 256-dimensional space so that a candidate library encoded once can be reused across targets. To address the risk that sequence-based dual encoders without 3D pocket constraints readily succumb to “ligand bias”, ^19–21^ ProSift constructs a target-anchored competing-candidate strategy: under the same protein query, each known active ligand competes simultaneously against chemically similar hard negatives, active molecules from other targets, and random background compounds, directly aligning training with intra-target ranking and forcing the model to resolve both local chemical differences and target-specific binding signals.

We systematically validate ProSift across three dimensions: first, evaluating early enrichment and performance retention after 90% sequence-homology filtering across four public benchmarks (DUD-E, DUD-AD, DEKOIS 2.0, and LIT-PCBA); ^19,22–24^ second, characterizing generalization boundaries through independent retraining under graded protein sequence homology, ligand fingerprint similarity, and Generic Murcko scaffold ^25^ filters; and third, measuring runtime on LIT-PCBA and full-matrix throughput across 99.5 billion pairs on a single A100 GPU to quantify ligand-reuse gains.

## Methods

### Training dataset curation and splitting

We integrated protein–small molecule bioactivity records from two public databases, BindingDB and ChEMBL, to construct the positive interaction set (Fig. 1b). ^26,27^ Three filters were applied to raw BindingDB entries: bioactivity was prioritized by IC_50_ (falling back to *K*_*d*_ when missing) with values strictly below 5 µM (entries containing inequality operators were evaluated by their numeric part); ligands had to be parseable by RDKit ^28^ with molecular weight not exceeding 500 Da; and protein sequences could not exceed 1,024 residues. Passing ligands were standardized to canonical isomeric SMILES preserving stereochemistry,^29^ merged with curated ChEMBL positive pairs, and deduplicated by the “(protein sequence, canonical SMILES)” pair. Each unique protein sequence was defined as an independent target, and a compound active against multiple targets was counted as a separate positive pair for each target.

To prevent leakage of highly homologous proteins across splits, we partitioned the dataset into a training set and an internal validation set at the target level: all positive pairs belonging to the same target were assigned to the same partition, and MMseqs2^30^ was used to control sequence homology between the two partitions at a 60% sequence identity threshold. The internal validation set was used exclusively for training monitoring and optimal checkpoint selection.

The complete dataset comprises 4,969 unique protein targets and 831,907 positive pairs; partition statistics are summarized in Table 1.

**Table 1:** Statistics of the ProSift training and internal validation datasets.

| Split | Protein targets | Positive protein–ligand pairs | Unique active ligands |
|---|---|---|---|
| Training | 4,516 | 746,013 | 524,354 |
| Internal validation | 453 | 85,894 | 67,318 |
| Total | 4,969 | 831,907 | — |

*Note:* Unique active ligands are counted independently within each split by canonical SMILES; compounds appearing in both splits are counted once in each row, and the dataset-wide unique count must be computed over the union of SMILES across both splits.

### Target-anchored competing candidate construction

In contrastive learning, the composition of negative samples directly governs the decision boundary learned by the model. When negatives consist solely of random background compounds, models can readily exploit global ligand-side differences—falling into “ligand bias”—while underutilizing target-specific matching signals. ^19–21^ Accordingly, we constructed a dedicated target-anchored competing candidate pool for each positive protein–active ligand pair (Fig. 1b), jointly incorporating local structural neighbors, cross-target active molecules, and broad random background compounds.

Specifically, using the active ligand in each positive pair as the anchor, we generated radius-2, 1,024-bit Morgan fingerprints with RDKit^18,28^ and selected three classes of candidates sequentially according to Tanimoto similarity *T* :

1. Chemically hard negatives (local discrimination). Up to 50 structural neighbors with 0.40 ≤ *T* ≤ 0.80 were retrieved from the ZINC library ^31^ per positive pair, compelling the model to distinguish subtle chemical differences. 2. Cross-target negatives (target specificity). Up to 50 molecules with *T <* 0.60 were randomly sampled from known active ligands of other targets per positive pair, suppressing ligand-side shortcut learning. 3. Random background negatives (broad coverage). If the first two stages yielded fewer than 100 candidates in total, molecules with *T <* 0.40 were randomly drawn from a ZINC background pool to fill the pool to 100 (or retained at the actual count if fewer qualified candidates were available).

All three steps excluded known active ligands of the current target as well as duplicate molecules already admitted to that target’s candidate pool by SMILES. All selected candidates served as presumed negatives for the query target during contrastive training, recognizing that their true activity against the query target may be unknown. With up to 100 anchored competitors per positive pair, the 746,013 training positive pairs correspond to over 73 million target-anchored negative pairs (≈75 million total training protein–ligand pairs).

### Dual-encoder model and contrastive training

To support repeated querying of the same compound library across multiple targets, ProSift employs a decoupled dual-encoder architecture that independently maps protein sequences and small molecules into a shared 256-dimensional hyperspherical space (Fig. 1c). Both pretrained backbone models remain frozen during training, and only lightweight projection and fusion modules (2.64 M trainable parameters) are optimized—preserving large-scale pretrained priors, mitigating overfitting on finite bioactivity data, and substantially reducing training and deployment overhead.

Protein tower. The protein tower uses frozen ESM-2 to extract sequence features;^16^ pretrained on massive co-evolutionary information from homologous sequences, ESM-2 implicitly encodes tertiary fold topology and conserved physicochemical microenvironments of potential binding interfaces. Let **h**_*p,i*_ ∈ℝ^1280^ denote the final-layer hidden vector of token *i* for protein *p*, and *a*_*p,i*_ its corresponding attention mask. As shown in Eq. 1, masked mean pooling removes padding artifacts from variable-length sequences and aggregates full-sequence context, followed by a three-layer MLP projection head *f*_*P*_ (1,280 → 512 → 512 → 256) that aligns general evolutionary priors to the molecular recognition space to yield the target vector **u**_*p*_.

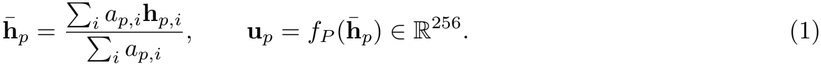

Ligand tower. Biophysically, protein–ligand binding depends jointly on two complementary factors: global physicochemical properties and overall scaffold characteristics, and local functional-group microenvironments that directly govern hydrogen bonding, hydrophobic contacts, *π*–*π* stacking, and steric hindrance—the latter often causing congeneric analogs with nearly identical scaffolds to exhibit stark affinity differences upon minor substituent changes (“activity cliffs”). Because pretrained SMILES representations excel at capturing the former but are less sensitive to localized substituent modifications, the ligand tower fuses ChemBERTa semantic features with radius-2, 1,024-bit Morgan topological fingerprints. ^17,18^ For molecule *l*, we extract the 768-dimensional vector 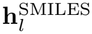 from the first token (‘[CLS]’) of the final layer of frozen ChemBERTa, while projecting the 1,024-bit binary fingerprint into a 512-dimensional feature 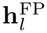 via a single-layer encoder to avoid over-smoothing the sharp sparse signals of key functional groups. As shown in Eq. 2, both modalities are mapped to 256 dimensions via independent branches (hidden dimension 512), and a gating network *f*_*G*_ takes their concatenated features to dynamically predict dimension-wise weights **g**_*l*_, adaptively balancing global physicochemical semantics against local interacting groups.

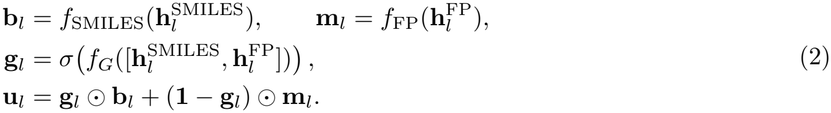

Here brackets denote vector concatenation, *σ* denotes element-wise sigmoid, and ⊙ denotes element-wise multiplication. Because the gating weights depend solely on ligand features and not on the query protein, the same ligand embedding is strictly reusable across targets. Hidden layers in all encoding and projection modules use LayerNorm, ^32^ GELU activation, ^33^ and dropout with probability 0.1.

Shared-space scoring and matrix retrieval. As shown in Eq. 3, outputs of both towers are ℓ_2_-normalized onto the unit hypersphere to eliminate norm-induced ranking bias, so that protein–ligand complementarity is directly measured by cosine similarity. Stacking batch query protein vectors and library ligand vectors row-wise into **Z**_*P*_ and **Z**_*L*_ allows a single matrix multiplication to yield the full score matrix **S**, whose rows sorted in descending order produce the ranked candidate list for each target (Fig. 1d); **Z**_*L*_ can be precomputed offline and persistently reused.

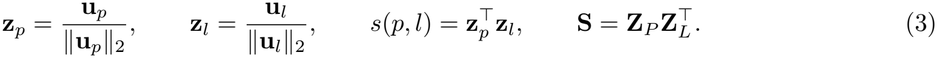

Target-anchored contrastive objective and optimization. To align training directly with ranking high-affinity ligands first for a given target, each positive ligand *l*^+^ is jointly normalized under the same query protein *p* against its *K* competing candidates 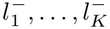 constructed in Section 2.2 using the InfoNCE loss, ^34^ as shown in Eq. 4.

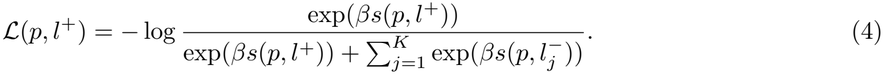

This formulation corresponds to a Boltzmann-type relative probability distribution over positive and negative candidates conditioned on the target; the learnable inverse-temperature parameter *β* = min(exp(*θ*), 30) (*θ* initialized to ≈ log 10) adaptively adjusts distribution sharpness, with an upper clamp of 30 preventing logit explosion and gradient instability late in training. ^14^

Before training, ESM-2 features, ChemBERTa features, and Morgan fingerprints are precomputed and cached offline so that only the lightweight projection and gating modules are updated. In the reference configuration, *K* = 100; training dynamically resamples 100 competitors per epoch from each positive pair’s pool to prevent overfitting (sampling with replacement when fewer than 100 are available, and skipping pairs with empty pools), while internal validation fixes per-pair sampling to ensure strict epoch-to-epoch comparability. Optimization uses AdamW ^35^ (learning rate 10^−4^, weight decay 5 × 10^−5^, batch size 512, FP16 mixed precision, up to 10 epochs). During training, symmetric feature-level augmentation is applied to both positive and negative ligands (ChemBERTa vectors with 0.15 dropout probability and Morgan fingerprint bits with 0.15 random masking probability) to improve representation robustness without introducing positive–negative distributional shortcuts. After each epoch, mean reciprocal rank (MRR) is computed on the internal validation set, and the checkpoint achieving the highest validation MRR is retained.

### Inference and long-sequence encoding

In practical screening, multi-domain proteins or large transmembrane receptors frequently exceed the training length limit, and naive truncation risks losing C-terminal functional domains or binding regions. Accordingly, ProSift automatically switches between direct encoding and truncation-free windowed encoding at inference based on sequence length: conventional-length sequences (up to 1,022 residues, i.e., at most 1,024 tokens including ESM-2 start/end special tokens) are encoded in a single forward pass and mean-pooled via Eq. 1 to obtain a 1,280-dimensional representation; longer sequences are partitioned from the N-terminus into truncation-free 1,024-residue windows (with an additional C-terminally aligned window appended whenever trailing residues remain, ensuring full-length coverage).

Each window is fed into ESM-2 with truncation disabled, and leading/trailing special tokens are stripped prior to pooling so that every residue vector within the window is fully preserved and aligned one-to-one with its original sequence position. Let *L* denote total sequence length, *c*_*r*_ the number of windows covering residue *r*, and **h**_*w,r*_ ∈ ℝ^1280^ the output vector of window *w* at position *r*; the final 1,280-dimensional target representation 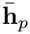 is aggregated with inverse-coverage weighting as shown in Eq. 5.

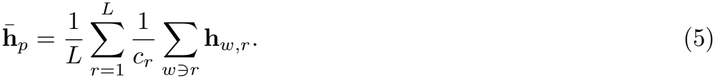

This aggregation is equivalent to averaging multi-window representations for each overlapping residue first and then equally weighting all residues across the full sequence, preserving local context without over-weighting overlapping regions. The resulting 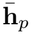 is passed through the protein projection head *f*_*P*_, normalized via Eq. 3, and scored against the ligand embedding matrix by dot product (Fig. 1d).

### Virtual screening benchmarks and evaluation metrics

To evaluate ProSift’s ranking accuracy and resistance to bias across diverse settings, we assessed four complementary public benchmarks (Fig. 2a–d): DUD-E (102 targets) ^22^ and DEKOIS 2.0 (81 targets) ^23^ represent physicochemical property–matched synthetic decoy benchmarks with 2D similarity constraints, with DEKOIS 2.0 further reducing the risk of latent active structures entering decoy sets; DUD-AD (102 targets) ^19^ uses known actives from other targets as decoys to specifically test target-specific recognition; and LIT-PCBA (15 target sets) ^24^ derives active and inactive labels directly from PubChem BioAssay high-throughput experimental screens ^36^ without constructed decoys. For every task, the target protein sequence served as the sole query, cosine similarities were computed via Eq. 3, and candidates were ranked in descending order within each task.

**Figure 2:**
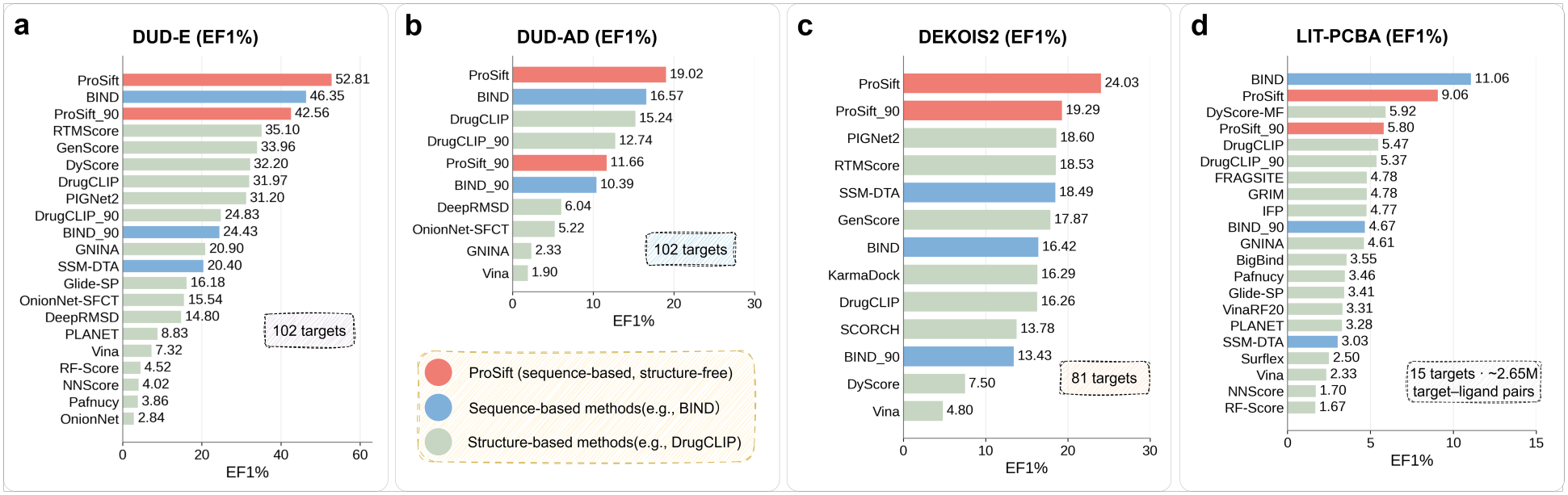
Early enrichment of ProSift and baseline methods across four virtual screening benchmarks. **a–d**, Target-averaged EF1% on DUD-E (102 targets), DUD-AD (102 targets), DEKOIS 2.0 (81 targets), and LIT-PCBA (15 target sets), respectively. ProSift_90 denotes models independently retrained after removing training proteins with ≥ 90% sequence identity to the corresponding benchmark targets.

Because downstream validation typically examines only a small fraction of top-ranked candidates, we adopted the enrichment factor at the top 1% (EF1%) as the primary metric, complemented by EF0.5% for stricter top-rank cutoffs. For a target candidate set of *N* molecules containing *A* labeled actives, with *a*_*k*_ actives in the top *k* ranked positions, the enrichment factor is defined as shown in Eq. 6.

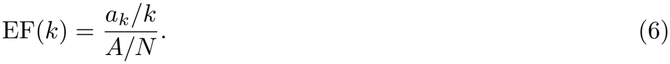

Here *k* = max(1, ⌊*Nq*⌋), where *q* = 0.01 and 0.005 correspond to EF1% and EF0.5%, respectively, with an expected value of 1 under random ranking. We also report the area under the receiver operating characteristic curve (AUROC) for global discrimination and Boltzmann-enhanced discrimination of ROC (BEDROC, *α* = 80.5), ^37^ which assigns exponential weight to early-ranked actives. All metrics were computed independently within each target containing both active and inactive labels using a single score sort key, and then macro-averaged with equal weight across all valid targets in each benchmark.

### Computational Results

#### ProSift achieves robust early enrichment across four public benchmarks

We compared target-averaged EF1% of ProSift across four public benchmarks against classical physics-based docking (Glide-SP, ^5^ AutoDock Vina ^38^), 3D deep scoring models (RTMScore, ^11^ GenScore, ^39^ PIGNet2, ^40^ GNINA ^41^), pocket-based contrastive retrieval (DrugCLIP ^12^), and sequence-based cross-interaction modeling (BIND ^13^) (Fig. 2a–d; all four metrics are summarized in Table 2). Querying solely from protein sequences, ProSift achieves the highest displayed EF1% on DUD-E, DUD-AD, and DEKOIS 2.0: on DUD-E (102 targets), ProSift reaches 52.81, exceeding reproduced BIND (46.35) by 6.46 and substantially outperforming RTMScore (35.10), GenScore (33.96), DrugCLIP (31.97), Glide-SP (16.18), and Vina (7.32) (Fig. 2a); on DEKOIS 2.0 (81 targets), ProSift attains 24.03, surpassing PIGNet2 (18.60), RTMScore (18.53), SSM-DTA ^42^ (18.49), BIND (16.42), and DrugCLIP (16.26) (Fig. 2c); and on DUD-AD (102 targets), where actives from other targets serve as decoys, ProSift reaches 19.02, likewise outperforming BIND (16.57), DrugCLIP (15.24), and DeepRMSD ^43^ (6.04) (Fig. 2b), confirming that target-anchored training effectively imparts target-specific recognition.

**Table 2:** Comprehensive evaluation of ProSift across four public virtual screening benchmarks.

| Benchmark | Targets / sets | EF0.5% | EF1% | AUROC | BEDROC (*α* = 80.5) |
|---|---|---|---|---|---|
| DUD-E | 102 | 55.38 | 52.81 | 0.9695 | 0.8317 |
| DUD-AD | 102 | 21.27 | 19.02 | 0.8728 | 0.5749 |
| DEKOIS 2.0 | 81 | 24.83 | 24.03 | 0.9036 | 0.7443 |
| LIT-PCBA | 15 | 12.94 | 9.06 | 0.6332 | 0.1047 |

*Note:* All metrics were computed within each target and macro-averaged with equal weight across all valid targets per benchmark. Checkpoints, baseline provenance, and evaluation coverage are detailed in Supplementary Table S1.

On the highly sparse, decoy-free experimental benchmark LIT-PCBA (15 target sets), ProSift achieves an EF1% of 9.06 (and EF0.5% of 12.94), clearly outperforming DyScore-MF ^44^ (5.92), DrugCLIP (5.47), GNINA (4.61), and Glide-SP (3.41), and trailing only reproduced BIND (11.06), which relies on pairwise cross-attention (Fig. 2d). Even where full-list separation is constrained by experimental assay noise, ProSift delivers 9–13-fold active enrichment over random selection at the top of the ranked list.

To rule out memorization of highly homologous training proteins, we removed training proteins sharing ≥ 90% sequence identity with each benchmark’s target sequences and retrained ProSift independently (ProSift_90; Fig. 2a–d). After excluding closely related targets, ProSift_90 not only substantially outperforms DrugCLIP_90 (24.83) and BIND_90 (24.43 / 13.43) on DUD-E (42.56) and DEKOIS 2.0 (19.29), but even remains above unfiltered RTMScore, PIGNet2, and DrugCLIP; on LIT-PCBA, ProSift_90 reaches 5.80, likewise exceeding DrugCLIP_90 (5.37), BIND_90 (4.67), and GNINA (4.61); only on DUD-AD (11.66) is it slightly below DrugCLIP_90 (12.74), while still exceeding BIND_90 (10.39) and DeepRMSD (6.04). Overall, ProSift_90 outperforms BIND_90 across all four benchmarks and outperforms DrugCLIP_90 on two of the three benchmarks where DrugCLIP_90 results are reported. Generalization boundaries under stricter similarity filtering are analyzed in Section 3.2.

#### ProSift retains cross-target and cross-scaffold generalization under stringent similarity filtering

To delineate the model’s dependence on training-data similarity and its generalization lower bound, we applied graded similarity filters separately along the protein and ligand dimensions, independently retrained ProSift for each condition, and evaluated all models alongside DrugCLIP on the same 102 DUD-E targets (Fig. 3). On the protein side, MMseqs2 local alignment (*E* ≤ 10^−3^)^30^ against DUD-E target sequences was used to remove training proteins (and all associated samples) at 90%, 60%, and 30% sequence identity cutoffs, while the “0%” condition set the minimum sequence identity to 0 to exclude all significant alignments under the same *E*-value threshold. As filtering tightened, retained training positive pairs declined from 746,013 to 249,745 (33.5% of baseline; Supplementary Table S2), and ProSift achieved EF1% values of 42.56, 34.91, 21.11, and 11.12—exceeding DrugCLIP (24.83, 19.68, 17.77, and 9.14) at every level (Fig. 3a). Even after removing all significant sequence matches and roughly two-thirds of training positives, ProSift maintains >11-fold early enrichment over random ranking, demonstrating transferability to distant targets.

**Figure 3:**
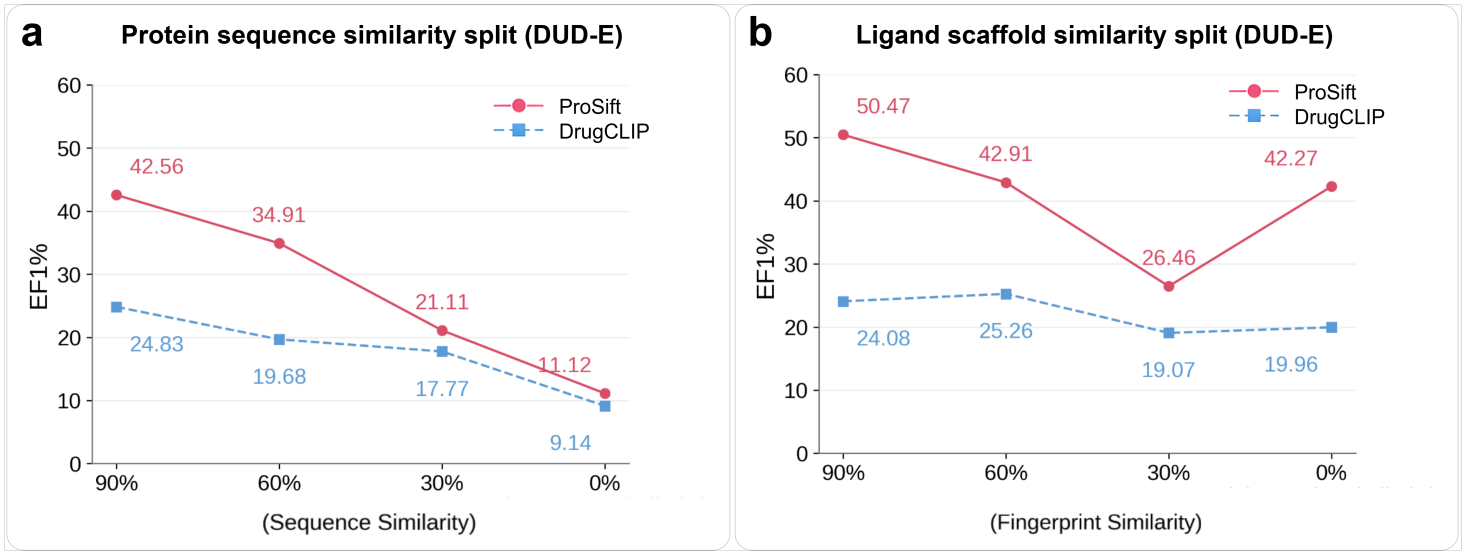
Early enrichment of ProSift and DrugCLIP on DUD-E after training-data similarity filtering. **a**, Protein sequence homology filtering, where “0%” excludes all significant MMseqs2 (*E* ≤ 10^−3^) alignments. **b**, Ligand structural similarity filtering, where 90%, 60%, and 30% correspond to maximum Morgan fingerprint Tanimoto cutoffs and “0%” corresponds to independent exact Generic Murcko scaffold exclusion. ProSift was independently retrained under each condition and evaluated on the same 102 DUD-E targets and candidate sets.

On the ligand side, we computed the maximum Morgan fingerprint (radius 2, 1,024-bit) Tanimoto similarity between each training molecule and all annotated DUD-E actives, retaining only molecules strictly below 0.90, 0.60, or 0.30. ProSift achieved EF1% values of 50.47, 42.91, and 26.46, consistently outperforming DrugCLIP (24.08, 25.26, and 19.07) and retaining a 7.39 margin at the strictest 0.30 cutoff (Fig. 3b). The “0%” condition in Fig. 3b represents an independent Generic Murcko scaffold exclusion rule: ^25^ Murcko scaffolds were extracted with RDKit, all atoms were converted to carbon and all bonds to single bonds, and any training molecule sharing an identical generic scaffold with any DUD-E active was excluded (acyclic molecules were retained). Under this condition, ProSift achieved an EF1% of 42.27, well above DrugCLIP (19.96). The higher EF1% under scaffold exclusion relative to the 0.30 fingerprint filter reflects differences in both filtering mechanism and retained training volume (Supplementary Table S2): the 0.30 whole-molecule fingerprint filter reduced non-empty training targets to 2,619 and training positive pairs to 151,515 (20.3% of baseline), whereas generic scaffold exclusion retained 3,721 targets and 446,410 positive pairs (59.8% of baseline, 2.95× the 0.30 cutoff), while allowing distinct core scaffolds to share local functional-group and pharmacophoric microenvironments.

#### Decoupled dual encoders enable nearly 100-billion-pair screening on a single GPU

We first benchmarked the runtime of ProSift, DrugCLIP, and BIND on LIT-PCBA using a single NVIDIA RTX 3090 GPU, alongside reference runtimes for PLANET, ^45^ Uni-Dock, ^10^ and Glide-SP ^5^ (Fig. 4a). Starting from raw sequences and SMILES, ProSift completes encoding and scoring in 18 min—roughly 240× faster than Glide-SP (3 days) and 30× faster than BIND (measured 9 h), which requires pairwise cross-attention. Compared with DrugCLIP (measured 22 min), which also uses dual-encoder retrieval, ProSift not only runs 4 min faster during measured execution, but DrugCLIP’s timing starts from preprocessed 3D inputs and omits upstream 3D protein structure preparation, binding-pocket identification, and ligand 3D conformer generation and force-field optimization.

**Figure 4:**
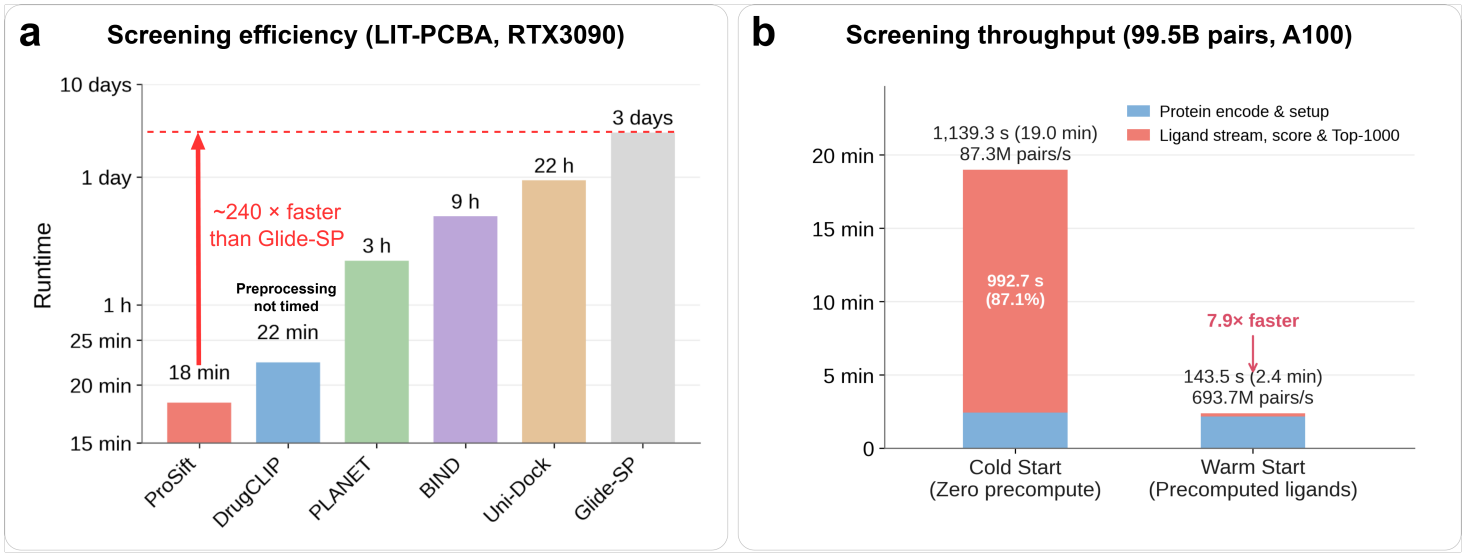
Screening runtime comparison and single-GPU large-scale pairwise throughput. **a**, Runtime comparison on LIT-PCBA. Runtimes for ProSift, DrugCLIP, and BIND were measured on a single NVIDIA RTX 3090 GPU (24 GB VRAM, 128 GB RAM, 16 CPU cores); preprocessing time was not recorded for DrugCLIP, including 3D protein structure preparation, binding-pocket identification, and ligand 3D conformer generation and force-field optimization. Runtimes for PLANET, Uni-Dock, and Glide-SP are shown as references. **b**, Cold-start and warm-start timings and throughputs on a single NVIDIA A100 80GB PCIe GPU (32 GB host-memory allocation, bounded-queue streaming) for 10,000 human proteins against 9,951,340 MCE MegaUni ligands (≈99.5 billion pairs). Warm start reuses only precomputed FP16 ligand vectors and still includes on-the-fly protein encoding; both primary timings exclude candidate metadata lookup and output writes.

To assess scalability for proteome-scale multi-target screening against multi-million-compound libraries, we evaluated full-matrix scoring on a single NVIDIA A100 80GB PCIe GPU across 10,000 reviewed human UniProt sequences ^46^ (median length 415 residues, P95 1,465 residues; Supplementary Table S3) and all 9,951,340 ligand records of the MCE MegaUni 10M library (99,513,400,000 pairs, 99.5 billion pairs in total, retaining Top-1,000 hits per target; Fig. 4b). From a zero-precomputation cold start beginning with raw FASTA and SMILES, total runtime is 1,139.28 s (18.99 min; 87.35 million pairs/s), of which streaming ligand encoding, scoring, and ranking account for 992.66 s (16.54 min, 87.1%), representing the primary bottleneck. From a warm start that reuses offline-precomputed 256-dimensional FP16 ligand vectors (one-time library build taking 17 min 04 s and 4.75 GiB of storage) while still encoding all 10,000 query proteins on the fly from FASTA, total runtime drops to 143.45 s (2.39 min; 693.7 million pairs/s), yielding an 7.9× speedup. In this regime, the bottleneck shifts to query protein preparation (130.22 s, 90.8%), whereas streaming ligand-vector reads, full-matrix scoring, and Top-1,000 retrieval take only 13.23 s (9.2%). Both primary timings exclude metadata lookup and output file writes; across all 10,000 targets, cold- and warm-start Top-1,000 lists share an average overlap of 98.50% (median 98.5%), confirming that FP16 ligand reuse delivers nearly an order-of-magnitude speedup while preserving highly consistent rankings. In terms of hardware footprint, both runs executed via bounded-queue streaming within a 32 GB host-memory allocation without holding full-library features in RAM; for the cold-start job running under a 24-core CPU allocation (including 16 parallel RDKit worker processes), PyTorch peak allocated GPU memory during the streaming screening phase was only 6,580 MiB (6.43 GiB, 8% of the 80 GB VRAM) (full resource configuration, stage breakdown, and rank consistency are detailed in Supplementary Table S4).

## Discussion

ProSift demonstrates that combining pretrained protein language representations, gated multimodal ligand encoding, and target-anchored contrastive learning enables high early enrichment and high-throughput first-stage screening without relying on 3D structures or binding pockets. The practical utility of primary screening lies in reliably enriching actives within the limited number of candidates affordable downstream (Fig. 2): on the sparse experimental benchmark LIT-PCBA, ProSift exhibits lower full-list separation than on synthetic decoy sets yet maintains substantial top-rank enrichment, while its advantage on DUD-AD further confirms suppression of ligand bias by target-anchored training. Evaluating the utility of sequence-guided screening therefore requires considering both library composition and downstream capacity.

The ranking performance of sequence-guided models simultaneously reflects transferable sequence–chemical associations and training coverage (Fig. 3). Under progressively stricter protein or ligand similarity filters, ProSift consistently outperforms its baseline across all cutoffs while showing monotonic declines as similar training examples are removed. On the ligand side, Generic Murcko scaffold exclusion and whole-molecule fingerprint filtering target distinct structural relationships—distinct scaffolds can still share local functional-group microenvironments, and the two rules retain nearly a threefold difference in positive pairs—so interpreting cross-scaffold performance requires weighing both transferability and supervision scale. Future work should employ joint dual-side protein–ligand filtering to further define the generalization lower bound in unseen-target, unseen-scaffold regimes; moreover, full-sequence mean pooling is currently insensitive to subtle binding changes induced by single-point mutations, suggesting site-weighted or locally focused pooling strategies for mutant-selective screening.

In terms of computational scalability, the advantage of decoupled dual encoders stems from cross-target reuse of ligand representations (Fig. 4b). Once a ligand vector library is built offline, the dominant cost of repeated screening shifts from ligand encoding to query protein preparation, amortizing the one-time build cost over subsequent queries; for rapidly expanding libraries, incremental encoding and write costs should be accounted for in total cost analyses. Furthermore, cross-method speed comparisons depend heavily on timing boundaries, and ProSift’s elimination of 3D structure modeling, pocket detection, and conformer optimization confers a workflow simplification advantage beyond raw inference speed for targets lacking experimental structures. Ultimately, true binding affinity and functional activity of priority candidates surfaced by first-stage computational retrieval must be confirmed by experimental assays.

## Conclusion

We presented ProSift, a protein sequence–guided retrieval framework for large-scale first-stage virtual screening. By uniting frozen ESM-2 sequence representations, gated multimodal ligand encoding, and three-stage target-anchored contrastive learning, ProSift overcomes both structural error propagation and pairwise computational bottlenecks without requiring 3D receptor structures or pocket annotations: it achieves robust early enrichment across four diverse public benchmarks and stringent similarity-filtered retraining, while cross-target ligand reuse compresses nearly 100-billion-pair single-GPU screening to minutes. Combined with future dual-side generalization testing, site-sensitive local pooling, and closed-loop wet-lab validation, ProSift provides an efficient, scalable computational foundation for structure-free targets and proteome-scale ligand discovery.

## Acknowledgements

This work is financially supported by the Natural Science Foundation of Shandong Province (ZR2024MA071), the Taishan Scholars Program of Shandong Province (tstp20240807) and the National Natural Science Foundation of China (12574225).

## Data and Software Availability

### Data availability

Positive training and internal validation pairs were curated from the public databases BindingDB (https://www.bindingdb.org) and ChEMBL (https://www.ebi.ac.uk/chembl), and background molecules for competing negative pools were drawn from ZINC 15 (https://zinc15.docking.org). The four public virtual screening benchmarks (DUD-E, DUD-AD, DEKOIS 2.0, and LIT-PCBA) were obtained from their respective original public releases, and the 10,000 reviewed human protein sequences used for throughput benchmarking were obtained from UniProtKB/Swiss-Prot (https://www.uniprot.org). Access to and use of the commercial MedChemExpress (MCE) MegaUni 10M Virtual Diversity Library and derived files are governed by the provider’s license agreement. Core summary data for the main and supplementary figures are provided in the Supplementary Information (Supplementary Tables S1–S4).

### Code availability

Complete scripts for data preprocessing, target-anchored negative construction, similarity filtering, model training, benchmark evaluation, and high-throughput screening are openly available on GitHub (https://github.com/zhqzhang-lab/ProSift). Pretrained backbone models (ESM-2, ChemBERTa-2) are available through their respective official public channels.

## Author Contributions

Y.L., Y.Q. and W.L. conceived and directed the project, acquired financial support, supervised the research, and critically revised the manuscript. All authors discussed the results and approved the final version of the manuscript.

## Notes

The authors declare no competing financial interest.

## Notes

https://github.com/zhqzhang-lab/ProSift

### Competing Interest Statement

The authors have declared no competing interest.

