## Supplementary Information (Supplementary Tables S1-S4) for "ProSift: Ultrafast sequence-based contrastive learning for billion-scale virtual screening"

*Email: quyuanyuan@sdu.edu.cn and lwf@sdu.edu.cn


#### Supplementary Information

This document compiles the supplementary statistical tables referenced in the main text of *ProSift: Sequence-based contrastive learning for high-throughput virtual screening*, covering public benchmark evaluation coverage and full `ProSift_90` metrics (Supplementary Table S1), training-data similarity filtering retention and retraining results (Supplementary Table S2), human protein sequence length distribution and windowing statistics for single-GPU throughput benchmarking (Supplementary Table S3), and cold-/warm-start stage timing breakdown, hardware resource footprint, and rank consistency (Supplementary Table S4).

##### Supplementary Table S1. Public virtual screening benchmark coverage, full metrics, and baseline provenance

**Supplementary Table S1a.** Full evaluation metrics of ProSift and ProSift_90 across four public benchmarks. All metrics were computed independently within each target containing both active and inactive labels and then macro-averaged with equal weight across all valid targets per benchmark.

| Benchmark | Model version | Valid targets / sets | EF0.5% | EF1% | AUROC | BEDROC ($\alpha = 80.5$) |
|---|---|---:|---:|---:|---:|---:|
| DUD-E | ProSift | 102 | 55.38 | 52.81 | 0.9695 | 0.8317 |
| DUD-E | ProSift_90 | 102 | 47.16 | 42.56 | 0.9220 | 0.6554 |
| DUD-AD | ProSift | 102 | 21.27 | 19.02 | 0.8728 | 0.5749 |
| DUD-AD | ProSift_90 | 102 | 13.40 | 11.66 | 0.7885 | 0.3796 |
| DEKOIS 2.0 | ProSift | 81 | 24.83 | 24.03 | 0.9036 | 0.7443 |
| DEKOIS 2.0 | ProSift_90 | 81 | 21.03 | 19.29 | 0.8483 | 0.5600 |
| LIT-PCBA | ProSift | 15 | 12.94 | 9.06 | 0.6332 | 0.1047 |
| LIT-PCBA | ProSift_90 | 15 | 7.68 | 5.80 | 0.6267 | 0.0720 |

**Supplementary Table S1b.** Provenance and evaluation scope of baseline methods in Fig. 2. EF1% values for BIND and its 90% sequence-homology-filtered variant (BIND_90) were reproduced in this study on the corresponding benchmarks; metrics for all other structure-based and sequence-based baselines were taken from their respective original publications and published benchmark compilations.

| Baseline method | Category | Benchmarks covered in Fig. 2 | Data provenance |
| --- | --- | --- | --- |
| BIND / BIND_90 | Sequence cross-interaction | DUD-E, DUD-AD, DEKOIS 2.0, LIT-PCBA | Reproduced in this study (DUD-E: 46.35 / 24.43; DUD-AD: 16.57 / 10.39; DEKOIS 2.0: 16.42 / 13.43; LIT-PCBA: 11.06 / 4.67) |
| DrugCLIP / DrugCLIP_90 | Pocket-based contrastive retrieval | DUD-E, DUD-AD, DEKOIS 2.0, LIT-PCBA | Published benchmark results from corresponding literature |
| RTMScore / GenScore / PIGNet2 / GNINA / DyScore-MF / DeepRMSD | 3D scoring or deep-learning docking | Respective benchmark panels | Published benchmark results from corresponding literature |
| SSM-DTA | Sequence-based affinity prediction | DUD-E, DEKOIS 2.0, LIT-PCBA | Published benchmark results from corresponding literature |
| Glide-SP / AutoDock Vina | Classical physics-based docking | DUD-E, DUD-AD, DEKOIS 2.0, LIT-PCBA | Published benchmark results from corresponding literature |

#### Supplementary Table S2. Data retention and DUD-E evaluation under training-data similarity filtering

To quantitatively characterize ProSift's dependence on training-data similarity, each filtering condition was independently retrained after removing the corresponding similar training examples and evaluated on the same 102 DUD-E targets and candidate sets. The unfiltered baseline (`cross_60`) comprises 746,013 training positive pairs; with up to 100 target-anchored competitors per positive pair, this corresponds to over 73 million training negative pairs ($\approx$75 million total training protein–ligand pairs).

**Supplementary Table S2a.** Protein sequence homology filtering (MMseqs2 local alignment, $E \leq 10^{-3}$) using the 102 DUD-E target sequences as references.

| Filtering condition | Training positive pairs (% of baseline) | Internal val. positive pairs | EF0.5% | EF1% | AUROC | BEDROC ($\alpha = 80.5$) |
|---|---:|---:|---:|---:|---:|---:|
| Unfiltered baseline (`cross_60`) | 746,013 (100.0%) | 85,894 | 55.38 | 52.81 | 0.9695 | 0.8317 |
| 90% sequence identity filter | 703,560 (94.3%) | 76,082 | 47.16 | 42.56 | 0.9220 | 0.6554 |
| 60% sequence identity filter | 590,027 (79.1%) | 60,073 | 40.15 | 34.91 | 0.8866 | 0.5424 |
| 30% sequence identity filter | 318,889 (42.7%) | 29,723 | 25.83 | 21.11 | 0.8416 | 0.3465 |
| 0% (all significant hits excluded) | 249,745 (33.5%) | 20,084 | 13.18 | 11.12 | 0.7736 | 0.1960 |

*Note:* The “0%” condition sets the minimum sequence identity threshold to 0 under the same $E \leq 10^{-3}$ search settings, excluding all significant MMseqs2 alignments.

**Supplementary Table S2b.** Ligand structural similarity filtering (Morgan fingerprint Tanimoto and Generic Murcko scaffold exclusion) using all annotated DUD-E actives as references.

| Filtering condition | Non-empty targets (of 4,516) | Training positive pairs (% of baseline) | Internal val. positive pairs | EF0.5% | EF1% | AUROC | BEDROC ($\alpha = 80.5$) |
|---|---:|---:|---:|---:|---:|---:|---:|
| Unfiltered baseline (`cross_60`) | 4,516 | 746,013 (100.0%) | 85,894 | 55.38 | 52.81 | 0.9695 | 0.8317 |
| Morgan Tanimoto $< 0.90$ | 4,461 | 716,642 (96.1%) | 84,087 | 53.52 | 50.47 | 0.9642 | 0.7916 |
| Morgan Tanimoto $< 0.60$ | 4,329 | 655,002 (87.8%) | 80,352 | 48.61 | 42.91 | 0.9462 | 0.6734 |
| Morgan Tanimoto $< 0.30$ | 2,619 | 151,515 (20.3%) | 22,944 | 31.75 | 26.46 | 0.9116 | 0.4513 |
| 0% (Generic Murcko scaffold exclusion) | 3,721 | 446,410 (59.8%) | 57,227 | 48.42 | 42.27 | 0.9471 | 0.6697 |

*Note:* Generic Murcko scaffold exclusion is an independent rule separate from fingerprint cutoffs; it removes training molecules sharing an identical Generic Murcko scaffold (all atoms converted to carbon and all bonds to single bonds) with any DUD-E active while retaining acyclic molecules. This rule retained $\approx 2.95\times$ as many training positive pairs as the 0.30 fingerprint filter and preserved more non-empty training targets (3,721 vs. 2,619).

#### Supplementary Table S3. Length distribution and windowing statistics of human protein sequences in A100 throughput benchmarking

**Supplementary Table S3.** Full-length amino acid residue distribution and encoding breakdown of the 10,000 reviewed human UniProt sequences used in both cold-start and warm-start A100 throughput runs (Fig. 4b).

| Sequences | Min | Mean | Median (P50) | P95 | P99 | Max | Direct-encoded ($\leq$ 1,022 aa) | Window-encoded ($>$ 1,022 aa) |
|---:|---:|---:|---:|---:|---:|---:|---:|---:|
| 10,000 | 2 | 558.57 | 415 | 1,465 | 2,803 | 14,507 | 8,855 (88.55%) | 1,145 (11.45%) |

*Note:* Lengths are in amino acid residues; the $p$-th quantile is the $\lceil pn \rceil$-th order statistic in ascending length order ($n = 10{,}000$). The 1,145 long sequences were partitioned into 2,651 windows of 1,024 residues and aggregated via inverse-coverage-weighted pooling so that each input sequence produced a single 256-dimensional target retrieval vector.

### Supplementary Table S4. Stage timings, rank consistency, and hardware footprint for ≈99.5-billion-pair single-A100 screening

**Supplementary Table S4a.** Overall cold-start and warm-start timings and throughputs on a single NVIDIA A100 80GB PCIe GPU across 10,000 human proteins and 9,951,340 MCE MegaUni ligands (99,513,400,000 pairs in total, retaining Top-1,000 per target).

| Screening mode | Scored pairs | Protein prep. & setup (s) | Ligand stream / retrieval & Top-1,000 (s) | Total time (s / min) | Throughput (pairs/s) |
| --- | ---: | ---: | ---: | ---: | ---: |
| Cold start (zero precomputation) | 99,513,400,000 | 146.62 (12.9%) | 992.66 (87.1%) | 1,139.28 / 18.99 | $8.735 \times 10^7$ |
| Warm start (precomputed ligands only) | 99,513,400,000 | 130.22 (90.8%) | 13.23 (9.2%) | 143.45 / 2.39 | $6.937 \times 10^8$ |

*Note:* Both primary timings start from raw protein FASTA and exclude candidate metadata lookup and final output file writes. Offline ligand-library precomputation (encoding and writing FP16 vectors) is reported separately as a one-time build cost of 17 min 04 s, generating ≈4.75 GiB (5,095,086,080 B) of 256-dimensional FP16 ligand vectors.

**Supplementary Table S4b.** Warm-start streaming retrieval breakdown and full-proteome cold/warm Top-1,000 rank consistency.

| Metric | Measured value | Description |
| --- | ---: | --- |
| Disk memory-mapped read (`disk_read_s`) | 2.98 s | Reading 4.75 GiB vectors from disk to host RAM (effective bandwidth 1.59 GiB/s) |
| Host-to-device transfer (`h2d_s`) | 1.10 s | Effective transfer bandwidth 4.32 GiB/s |
| GPU tiled matrix multiplication (`gpu_matmul_s`) | 1.05 s | Full ≈99.5-billion-pair FP16 tiled inner products |
| GPU Top-1,000 selection & sorting (`gpu_topk_s`) | 6.37 s | Per-tile selection, running merge, and final sort |
| Score validation, D2H return & overhead | 1.73 s | Finiteness validation (1.66 s), D2H return (0.04 s), and scheduling overhead (0.03 s) |
| Mean Top-1,000 overlap across 10,000 targets | 98.50% | Aligned by `(target_id, Ligand_ID)` (median 98.5%, minimum 92.6%) |
| Pooled score MAE on shared hits | 0.000554 | Arising from BF16 (cold start) vs. FP16 (warm start) storage/scoring precision |

**Supplementary Table S4c.** Hardware allocation, concurrent process architecture, and memory footprint on a single NVIDIA A100 80GB PCIe GPU.

| Resource | Cold start (zero precomputation) | Warm start (precomputed ligands only) |
| --- | --- | --- |
| GPU hardware | 1 × NVIDIA A100 80GB PCIe | 1 × NVIDIA A100 80GB PCIe |
| CPU allocation & process topology | Slurm allocation of 24 CPU cores; 16 parallel RDKit CPU worker processes + 1 file-reader process + 1 GPU inference process (with 1 tokenization prefetch thread) + 1 main coordinator process (plus 1 short-lived startup process that encodes the 10,000 proteins with ESM-2 and immediately exits to release GPU memory) | Slurm allocation of 8 CPU cores; single process performing on-the-fly protein encoding and memory-mapped streaming retrieval |
| Host memory allocation & strategy | Slurm allocation of 32 GB RAM; end-to-end bounded-queue streaming without caching full-library features in RAM (queue buffer capped at hundreds of MB to a few GB) | Slurm allocation of 32 GB RAM; chunked memory-mapped (`mmap`) streaming over 4.75 GiB FP16 vectors |
| Peak GPU memory | PyTorch peak allocated VRAM during streaming screening: 6,580 MiB (≈6.43 GiB, ≈8% of 80 GB VRAM) | PyTorch peak allocated VRAM during streaming retrieval: 1,947.49 MB (excluding protein-encoding peak) |

*Note:* Host-side `MaxRSS` accounting was not enabled in Slurm `sacct` on the cluster, so exact host RAM peaks were not logged; both runs completed stably within the 32 GB host-memory allocation. LIT-PCBA runtime comparisons (Fig. 4a) were measured on a single NVIDIA RTX 3090 GPU (24 GB VRAM, 128 GB RAM, 16 CPU cores).
